# Particle curation based on self-consistency across stochastic refinement runs

**DOI:** 10.64898/2026.12.12.773611

**Authors:** Ariana Peck, Mohammadreza Paraan, Joshua Hutchings, Bridget Carragher, David A. Agard, Shawn Zheng

## Abstract

Despite recent advances in particle picking for cryo-electron tomography data, extensive curation is often needed to remove false positives prior to subtomogram averaging. Here we leverage the nondeterministic behavior of Relion-5’s refinement routine to distill high-quality particles by selecting picks that consistently refine to similar poses and positions against a low-resolution template. We demonstrate this strategy of refinement consistency filtering on low-ranked submissions to a machine learning Kaggle challenge and template-matching picks with high false positive rates for a cellular dataset. This selection scheme recovers molecular features absent from the template and more reliably isolates target particles compared to 3D classification across three in situ species. Refinement consistency filtering relies on metrics directly related to refinement quality and resolution to provide a simple but effective strategy for particle curation.

## Introduction

Cryo-electron tomography (cryoET) enables imaging detailed views of subcellular structures and macromolecules in situ [1]. A critical bottleneck in cryoET analysis is particle picking, which localizes densities in noisy, crowded tomograms that correspond to specific molecular species [2]. Subtomogram averaging (STA) can then be applied to align the identified particles and reconstruct the species through averaging, which overcomes the missing wedge of information and low signal-to-noise ratio of individual picks [3]. However, achieving a subnanometer-resolution subtomogram average requires a sufficiently homogeneous set of particles [3].

Numerous particle picking tools have been developed, including generalist “blob” pickers [4], template matching [5], and machine learning-based segmentation methods [6], [7], [8], [9], [10]. Despite recent improvements in the specificity of picking techniques, these approaches are often still confounded by high-contrast features like membranes and ice contamination and perform poorly for low molecular weight species [11]. As a result, candidate picks are frequently curated by 3D classification to improve resolution [12]. A drawback of this approach is the need to pre-specify a discrete number of classes without prior information about the degree of pick heterogeneity, which may require more classes than stable classification permits [13]. Due to inaccuracies in 3D classification, many correct particles are discarded while false positives often remain, which is particularly problematic for low abundance species [12], [13].

Here we present an alternative curation strategy that selects self-coherent particles across independent, stochastic refinement runs against a low-resolution template. Alignment reliability was previously tested as a metric for initial map selection and validation in cryo-electron microscopy [14]. Here we show that coordinate and pose reliability can further be leveraged as a measure of individual pick quality in cryoET.

This strategy of refinement consistency filtering successfully distills target particles from low-ranked submissions to CZII’s CryoET Object Identification Kaggle challenge [11] and from template-matching picks for a benchmark sample of plunge-frozen *E. coli* [15], in all cases recovering molecular features absent from the template. Across three in situ targets, this approach performed comparably to or better than curation by classification for two species; in the third case, it retained a smaller but more structurally coherent subset of picks. Refinement consistency filtering provides a simple but general approach to distill high-quality particles based on metrics directly related to refinement quality and resolution.

## Methods

### Tilt-series data

The phantom and *E. coli* benchmark datasets are published on the CryoET Data Portal [16] (DS-10446 and DS-10493), with tilt-series processing described in Refs. [17] and [15], respectively.

### Particle picking

For the phantom dataset, the 580th, 743rd, and 611th ranked-teams’ submissions to a Kaggle challenge for particle picking were respectively used as initial picks for apoferritin, beta-galactosidase, and thyroglobulin. These submissions were chosen because they yielded the lowest-resolution structures among the 20 teams analyzed in depth [11]. The picks consisted of the predicted coordinates for each species but no pose information. For the *E. coli* benchmark dataset, template matching was performed using PyTom-match-pick to generate an initial set of picks [5]. Templates were generated by resizing reference maps (EMD-8750, 12250, and 66639 respectively for GroEL, 30S, and 50S) to 10 Å. Template matching was run on 10 Å tomograms reconstructed by AreTomo3 [18] and denoised by IsoNet2 [19]. Candidate picks were selected using PyTom’s baseline thresholding approach for 30S and 50S. The GroEL picks were thresholded more leniently by applying a reduced default ratio of the local correlation coefficient to the background standard deviation to increase false positives.

### Refinement consistency filtering

Replicate Relion-5 Refine3D jobs were performed using identical parameters for each set of picks [20]. Refinement jobs were run on data at bin 6 (9 Å/pixel) for beta-galactosidase, thyroglobulin, 30S, and 50S and bin 2 (3 Å/pixel) for apoferritin and GroEL against a reference volume. The references were generated by lowpass filtering deposited maps to 20 Å for apoferritin (EMD-41923), 40 Å for beta-galactosidase (EMD-0153) and thyroglobulin (EMD-24181) as in Ref. [11], and 30 Å for GroEL (EMD-8750 [21]), 30S (EMD-12250 [22]), and 50S (EMD-66639 [23]).

Particles’ coordinate and pose discrepancies across independent refinement runs were calculated as follows. Each pick’s coordinate discrepancy was computed as the mean pairwise distance between all pairs of coordinates across refinement runs. The pose discrepancy was computed as the mean pairwise geodesic distance across runs, with symmetry accounted for in the case of non-C1 species. For two runs, symmetry was handled by minimizing the geodesic distance over the point group’s symmetry operations. For three or more runs, the geodesic distance was computed over the symmetry-aligned set, which was generated as follows. The consensus pose was initialized as the medoid, i.e. the orientation with the smallest summed symmetry-aware distance to all others. Each pose was assigned the symmetry operation that minimized its distance to the consensus, and the consensus was then updated to the chordal (L2 quaternion) mean of the symmetry-mapped set. This step was iterated to convergence. Mean pairwise distances rather than mean distances to the consensus were used to make the discrepancy values independent of the number of runs. Thresholds of <10° pose and <10 Å coordinate discrepancy were used for all species to test the effectiveness of this approach without parameter tuning. However, it is likely that higher recall and precision could be achieved by adjusting these thresholds on a per-species basis. Particle poses were discarded, and only the mean pick positions for the curated subsets were exported for STA. Picks within the species’ diameter of a tomogram boundary were also excluded.

### 2D classification

Per-particle projections were generated by cropping out a subvolume centered on each pick in its tomogram. Subvolumes were then projected along the z-axis and assembled into a 2D particle stack. Each particle’s image was contrast-inverted and z-normalized based on the mean and standard deviation of its background, where the background was composed of the pixels outside the central circular region spanning 90% of the image’s radius. Relion’s 2D classification routine was run on the resulting particle stacks. Classes were evaluated based on visual inspection, and particles from the selected classes were mapped back to their positions in the tomograms for downstream STA. This workflow follows the strategy used previously to label the phantom dataset [17].

### STA

The py2rely software package, which leverages the CCPEM-pipeliner to automate Relion-5 workflows, was used for STA [11], [20], [24]. For the phantom species, reference-based STA was performed as previously described for consistency with prior work [11]. For the *E. coli* ribosomal species, ab initio STA was run starting with de novo model generation and refinement at 9 Å (bin 6), followed by re-extraction and refinement at 3 Å (bin 2). The final re-extraction and refinement were performed at 1.5 Å (bin 1), followed by rounds of Bayesian polishing and CTF refinement until either convergence or the maximum number of cycles was reached. The same STA workflow was used for GroEL, except the first steps were performed at 3 Å (bin 2). For comparison with 3D classification, a Relion-5 Class3D job without alignment was run after de novo or template-based model generation using 5 classes for GroEL and 30S and 2 classes for 50S. Classes were selected based on visual inspection, and the reconstruction pipeline was resumed.

Resolution estimates were based on the spatial frequency at which the map-model Fourier shell correlation (FSC) dropped to 0.5 [25]. For the phantom species, the FSC calculations used identical reference maps and masks as in Ref [11]. Specifically, reference maps were generated using ChimeraX’s molmap function from atomic models deposited under Protein Data Bank (PDB) IDs 6DRV and 7B75 for beta-galactosidase and thyroglobulin, respectively. For apoferritin, an experimental map (EMD-19880) was used as the reference with a mask applied to isolate the comparison to a single asymmetric unit. For the *E. coli* species, experimental maps EMD-8750 [21], EMD-55182 [26], and EMD-12250 [22] were respectively used as the reference for GroEL, 50S, and 30S. In the case of 30S, a mask was applied to omit the head domain in addition to the RimP and RsmA assembly factors present in the reference map [22]. These domains were excluded to prevent conformational and compositional heterogeneity from artificially depressing the resolution estimates. For all other species, a particle-shaped mask derived from the reference map was applied.

## Results

The refinement algorithm in Relion-5 is a local optimizer with stochastic behavior [20]. As a result, the refined positions and poses for an identical set of particles vary between independent runs, and these differences accumulate across successive refinement steps. To account for this variability, we previously performed replicate STA runs to assess submissions to a Kaggle challenge that tasked contestants with annotating a phantom dataset composed of six target species mixed with cellular lysate [11]. Compared to the ground truth labels, picks from low-ranking teams had more variable final positions and poses between independent STA runs (Fig. 1a). Though more evident after the final refinement, this pattern emerged during the first refinement step that coarsely aligned particles against a lowpass-filtered template (Fig. S1a). These observations suggest that refinement reproducibility on a per-particle level is diagnostic of pick quality and could be leveraged for curation.

**Figure 1.**
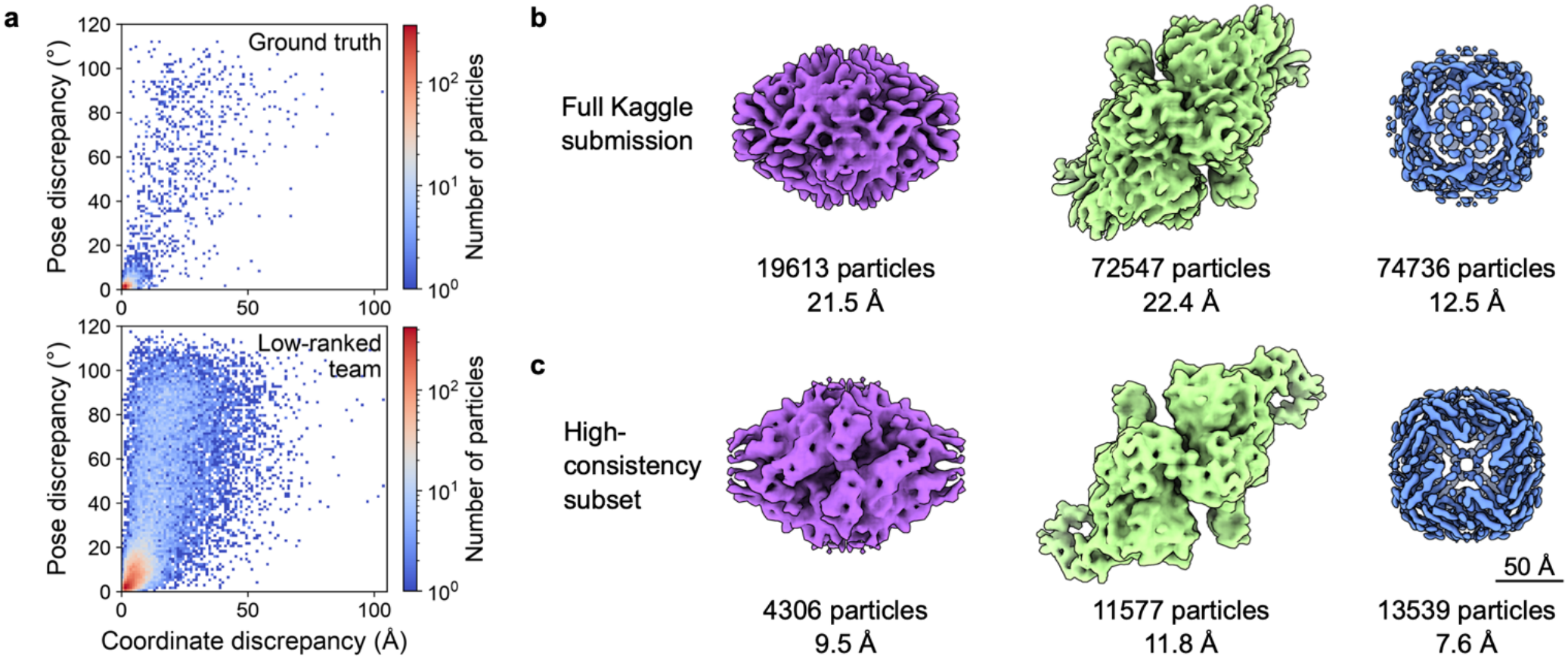
Curation of low-ranked Kaggle submissions by refinement consistency filtering. **a**. The discrepancy in particles’ final poses and positions between independent refinement runs is compared for the ground truth picks and a low-ranked submission for beta-galactosidase. Maps from **b**. the full Kaggle submission and **c**. the high-consistency subsets are displayed, with the particle counts and resolution noted below.

We evaluated refinement self-consistency as a selection metric on picks submitted by low-ranked teams for multiple species, which were over-picked by 1.8-2.7x compared to the 1st place team and 2.3-12x compared to the manually-labeled ground truth. (The ground truth labels and 1st place picks respectively suffered from false negatives and false positives, but the true counts for each species cannot be precisely determined [11].) In all cases, STA of the full submission yielded maps dominated by symmetry artifacts (Fig. 1b) [11]. The full submissions were then curated to retain self-consistent sets of particles with discrepancies of <10° and <10 Å between two independent template-based refinement runs. The curated picks, which accounted for only 16-22% of the full submissions, all yielded maps with the correct secondary structure, which was absent from the template (Fig. 1c, Fig. S2). Notably, this curation step improved the maps by 5 Å for apoferritin and 10 Å for the other species, with final resolutions within 1 Å of the 1st place team’s maps [11]. By contrast, low-consistency subsets of equal particle counts to the high-consistency subsets and pairwise discrepancies of >10° and >10 Å yielded degraded maps with worse resolution than the full submissions (Fig. S1b-c).

The phantom dataset has proven a useful testbed for methods development but does not recapitulate the molecular crowding of in situ samples. To assess refinement consistency filtering on cellular data, we applied it to a benchmark dataset of plunge-frozen *E. coli* over-expressing virus-like particles [15]. Template-matching picks for the bacteria’s native GroEL were leniently thresholded to yield an initial set of contaminated particles, with an estimated true positive fraction of 0.1. Selection of high-consistency particles with discrepancies of <10° and <10 Å across two independent refinement runs, as done for the phantom picks, resulted in a 7.8 Å map with poorly-resolved density in the barrel’s periphery (Fig. S3a). Repeating this curation step on the selected picks improved the continuity of the distal α-helices despite the same global resolution (Fig. S3b). By contrast, a single-round selection step that applied the same consistency thresholds across five independent refinement runs yielded a marginally better 7.5 Å map compared to the iterative approach and obviated the need for a second round (Fig. 2a, Fig. S3c-d).

**Figure 2.**
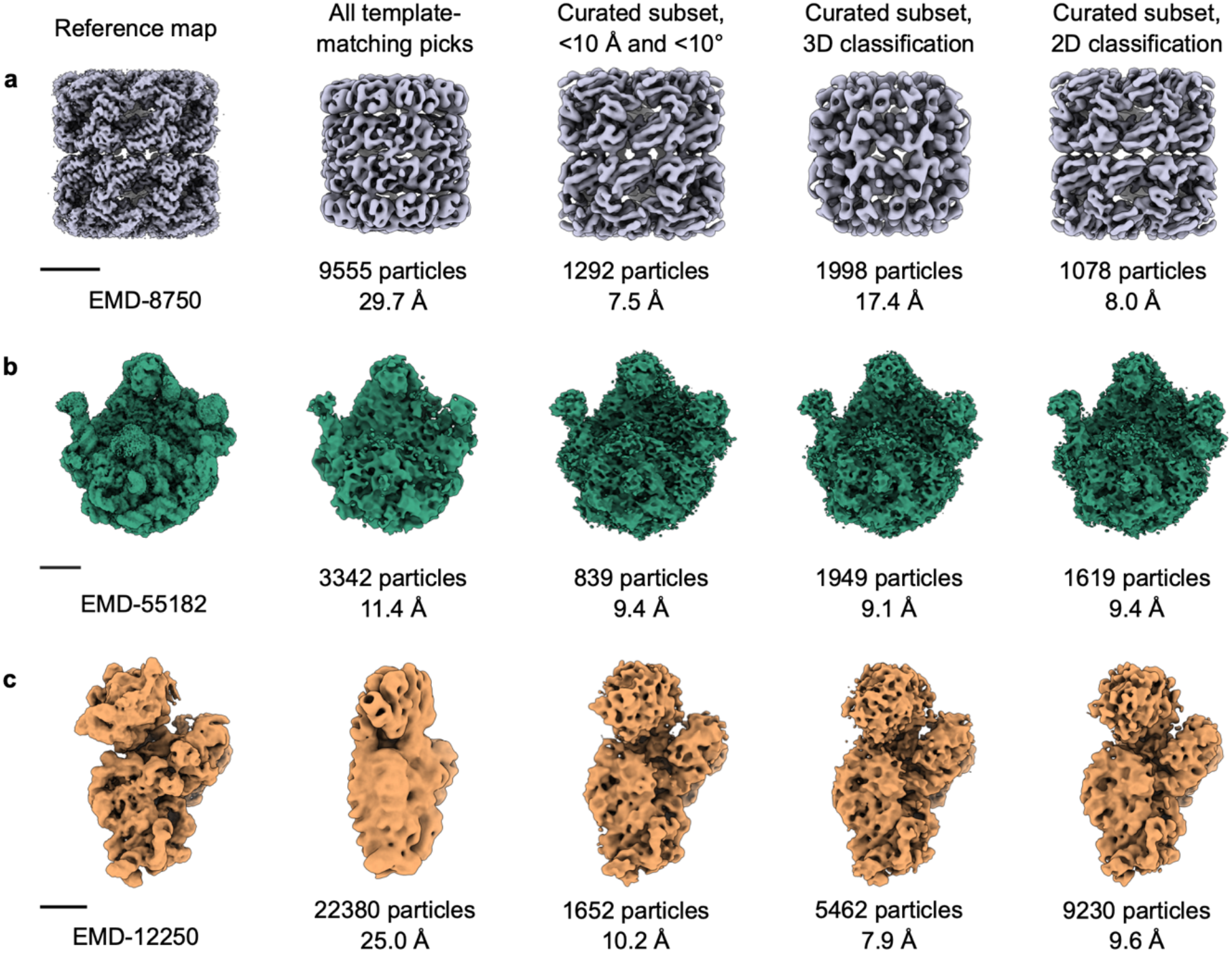
Comparison of refinement consistency filtering and classification for curating in situ species. Refined maps for the indicated picks are shown for **a**. GroEL, **b**. 50S, and **c**. 30S with the particle counts and map-model resolution listed below. For 30S, the FSC calculation was isolated to the body domain with the assembly factors omitted by masking to account for this species’ conformational ad compositional heterogeneity. Scale bars indicate 50 Å.

We applied this revised approach of selecting self-consistent particles across five independent refinement runs to curate the template matching picks for 30S and 50S in this same benchmark dataset. Although tuning the consistency thresholds would likely improve recall and precision, we maintained these at 10° and 10 Å to evaluate the generalizability of refinement consistency filtering without any parameter tuning. The resulting high-consistency subsets yielded 9.4 Å and 10.2 Å maps for 50S and 30S respectively (Fig. 2b-c), improving density for the peripheral stalks in the former and separating target particles from membrane contamination for the latter (Fig. S4a, Fig. S5a). The 30S map also showed a 17° rotation of the head domain and loss of assembly factors compared to the template (Fig. S4b), consistent with known heterogeneity for this species [22], [27].

We next compared refinement consistency filtering to the conventional approach of 3D classification without alignment, starting from the same set of template-matching picks. Reference-free classification failed to isolate target particles from contamination and yielded low-quality maps for all three species (Fig. S6). By contrast, reference-based classification showed mixed performance, with a 10 Å worse map for GroEL compared to refinement consistency filtering but 0.3 and 2.3 Å improvements respectively for 50S and 30S (Fig. 2). We further benchmarked refinement consistency filtering against 2D classification of per-particle projections generated from the tomogram picks (Fig. S5) [17]. 2D classification performed consistently well across all three species, resulting in maps of similar resolution to refinement consistency filtering for GroEL and 50S and a 0.6 Å better map for 30S (Fig. 2). The improved resolution achieved by both classification schemes for 30S is likely attributable to the 3.3-5.6x more particles retained compared to refinement consistency filtering. This disparity suggests that 10° and 10 Å consistency thresholds might be overly stringent and lead to low recall. However, size-matched controls randomly drawn from the 3D and 2D classification picks reduced resolution by 3.0 and 7.2 Å, respectively, indicating that refinement consistency filtering yielded a more structurally coherent subset (Fig. S7). A further drawback of 2D classification is the difficulty in resolving certain views. In the case of GroEL, for instance, only the top- and side-views resolved well in the class averages, resulting in preferred orientations among the selected particles (Fig. S5d).

Model bias is a perennial concern of template-based approaches [28]. However, multiple observations indicate that this template-based curation strategy recovers true particles and does not merely align noise. First, maps reconstructed from the high-consistency subsets featured secondary structure absent from the templates, which were lowpass-filtered to 20-40 Å (Fig. S2). Second, pose information was discarded after curation, and STA was run on unoriented particles. Though the phantom species were reconstructed using reference-based STA for consistency with prior work [11], the in situ examples were reconstructed de novo. Finally, the high-consistency subset yielded a 30S map in a compositional and conformational state distinct from the template (Fig. S4b). Though these molecular differences were unintentional, recovery of features deliberately omitted from a template has previously been used to rule out bias during template matching [29].

## Discussion

Here we demonstrate that refinement consistency filtering provides a simple but effective approach to particle curation. Across diverse molecular species in two distinct samples, this distillation approach consistently isolated target particles from candidate picks with high levels of contamination and was a robust alternative to the conventional approach of 3D classification as judged by STA map quality. Two advantages of refinement consistency filtering are its reliance on intuitive metrics directly related to resolution, in contrast to methods that require interpreting a high-dimensional latent space, and its general effectiveness without parameter tuning or manual selection of good classes. Though the examples presented here demonstrate its use across distinct molecular species, samples, and picking strategies, whether this approach generalizes to difficult-to-align targets like membrane proteins remains to be seen. Refinement consistency filtering might also extend to multi-species extraction from generalist blob-pickers, which would reduce the burden on picking routines to identify clean sets of particles.

## Data Availability

The phantom and *E. coli* benchmark datasets are publicly available on the CryoET Data Portal (DS-10446 and DS-10493, respectively).

## Code Availability

The curation code used in this manuscript is available at https://github.com/apeck12/sifter.

## Acknowledgements

We thank our colleagues at Biohub, Redwood Shores for valuable discussion. This work has been made possible in part by Biohub through a grant from the Chan Zuckerberg Initiative DAF, an advised fund of the Silicon Valley Community Foundation.

---

**Figure S1.**
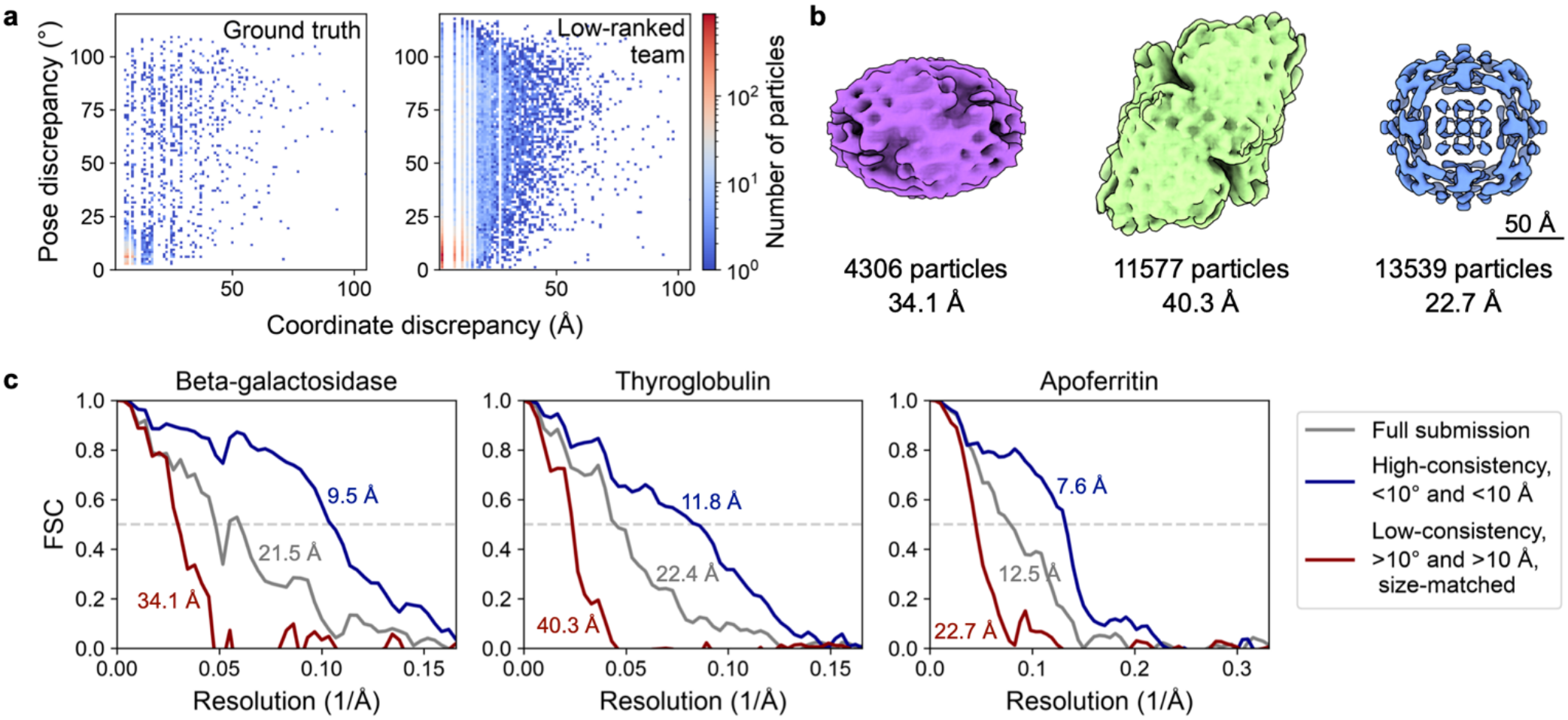
Unreliable poses and positions are diagnostic of low-quality particles. **a**. Picks’ pose and coordinate discrepancies across two independent template-based refinement runs at bin 6 are compared for the ground truth picks and a low-ranked submission for beta-galactosidase. **b**. Picks with discrepancies of >10° and >10 Å were randomly drawn to generate low-consistency subsets of equal size to the corresponding high-consistency subsets. These low-consistency subsets yielded maps at lower resolution than the full submissions. **c**. Map-model FSC curves for the indicated species are compared for the full submissions (grey), high-consistency subsets (blue), and low-consistency subsets (red). Resolution estimates are listed beside each curve.

**Figure S2.**
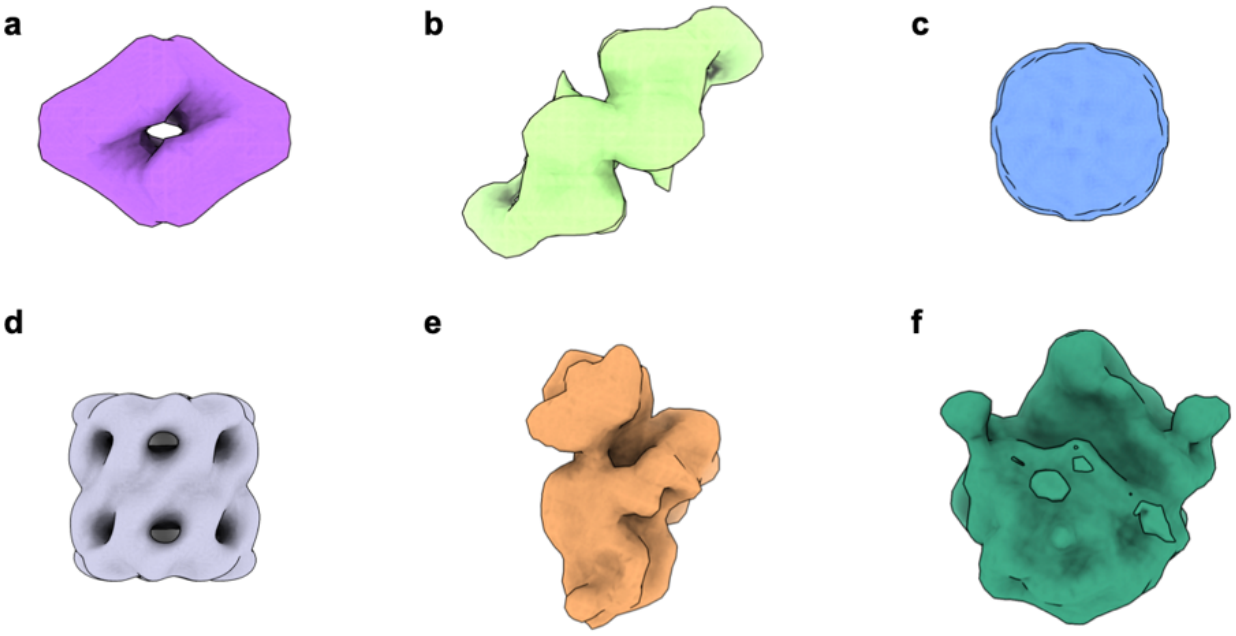
Reference maps used as templates during refinement. The lowpass-filtered templates are shown for **a**. beta-galactosidase, **b**. thyroglobulin, **c**. apoferritin, **d**. GroEL, **e**. 30S, and **f**. 50S.

**Figure S3.**
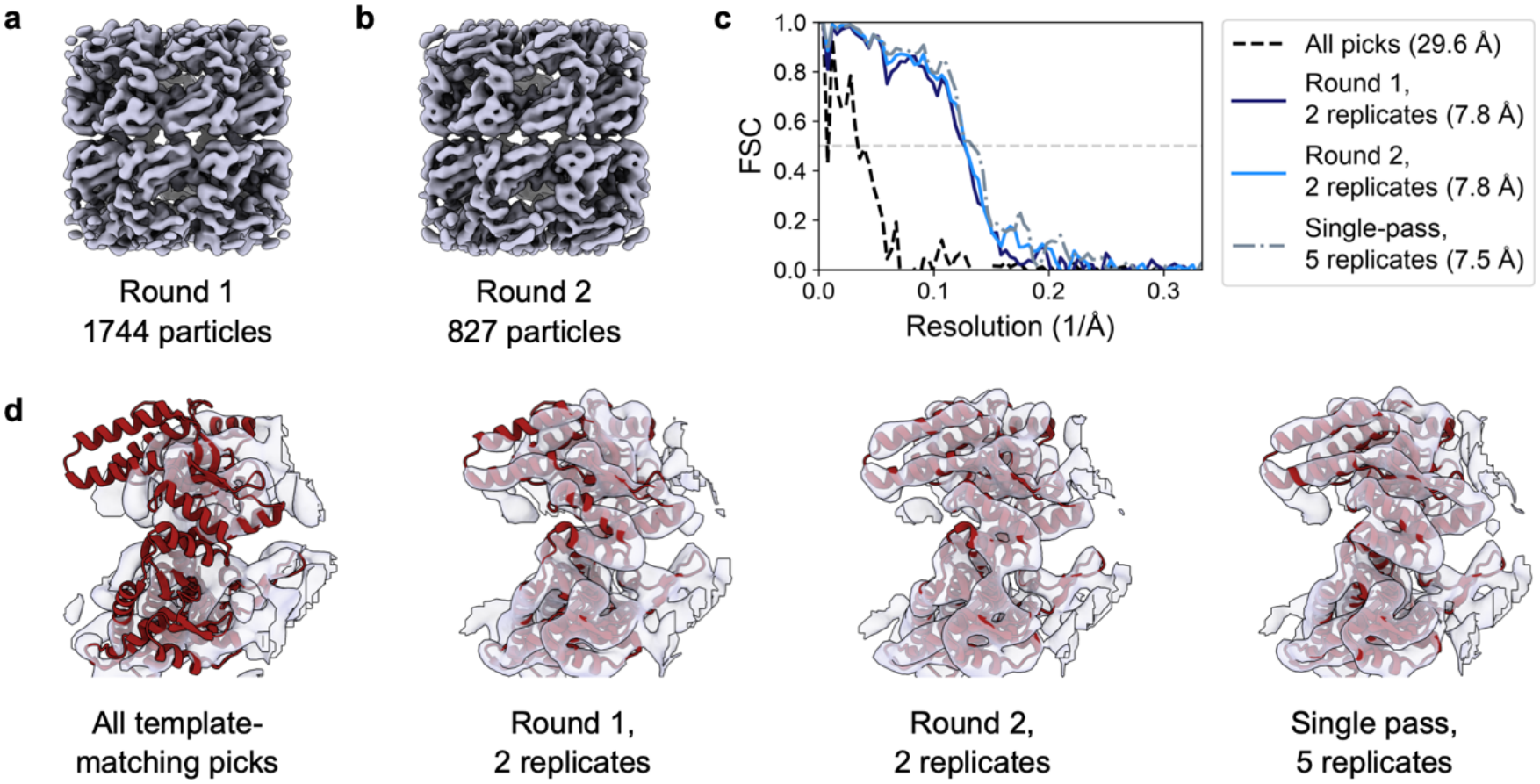
Comparison of iterative rounds of filtering using 2 replicates versus a single pass across 5 replicates. **a**. The high-consistency subset with coordinate and pose discrepancies of <10 Å and <10° between two refinement runs was selected. **b**. A second round of curation was performed by applying identical thresholds to two independent refinement runs starting from the high-consistency subset shown in **a. c**. The map-model FSC curves are compared among these subsets, the full set of picks (dashed black line), and the high-consistency subset selected from a single round of filtering across five replicate refinement runs (dashed slate line). The latter applied the same thresholds as both rounds in the iterative approach. FSC crossings above 100 Å were excluded because the number of datapoints in these resolution shells makes them statistically unreliable. **d**. Insets show the density for a single asymmetric unit overlaid on the reference structure (PDB ID: 5W0S) for the indicated set of picks.

**Figure S4.**
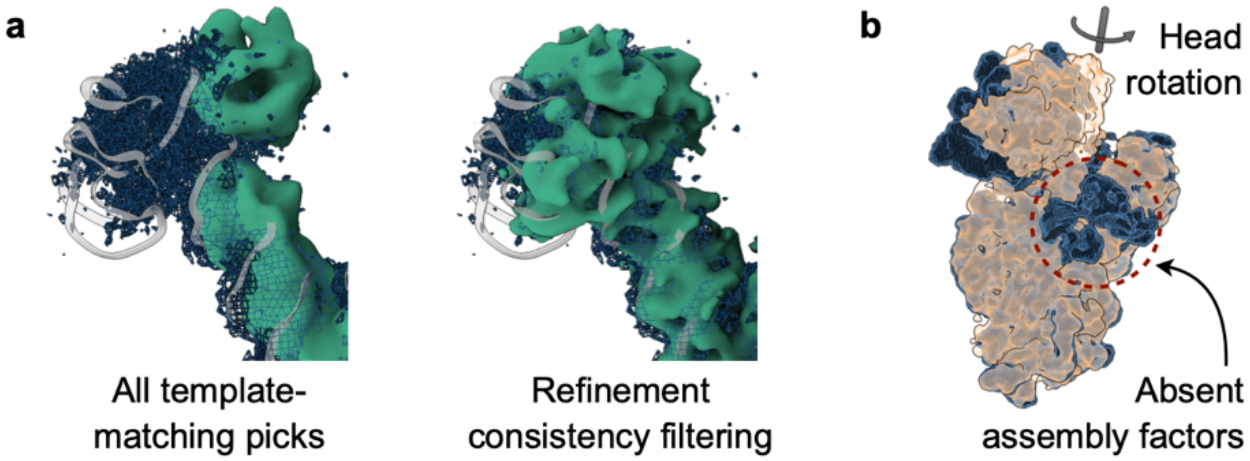
Comparison of maps from refinement consistency filtering to reference structures for the ribosomal species. **a**. Insets of the 50S L1 stalk are shown for the indicated map (green surface), which is overlaid on the reference map used for the FSC comparison (blue mesh) and its associated atomic model (cartoon, PDB ID 9SS4). The template map used for curation had similar L1 stalk density but no atomic model. **b**. The refined 30S map from refinement consistency filtering (orange surface) is overlaid on the reference map (blue mesh) that was used as the template. The reference atomic model is shown in cartoon, with assembly factors present in the template but absent from the refined map circled in red. Rotation of the head domain is also evident, with the axis and direction of rotation indicated by the cylinder and arrow.

**Figure S5.**
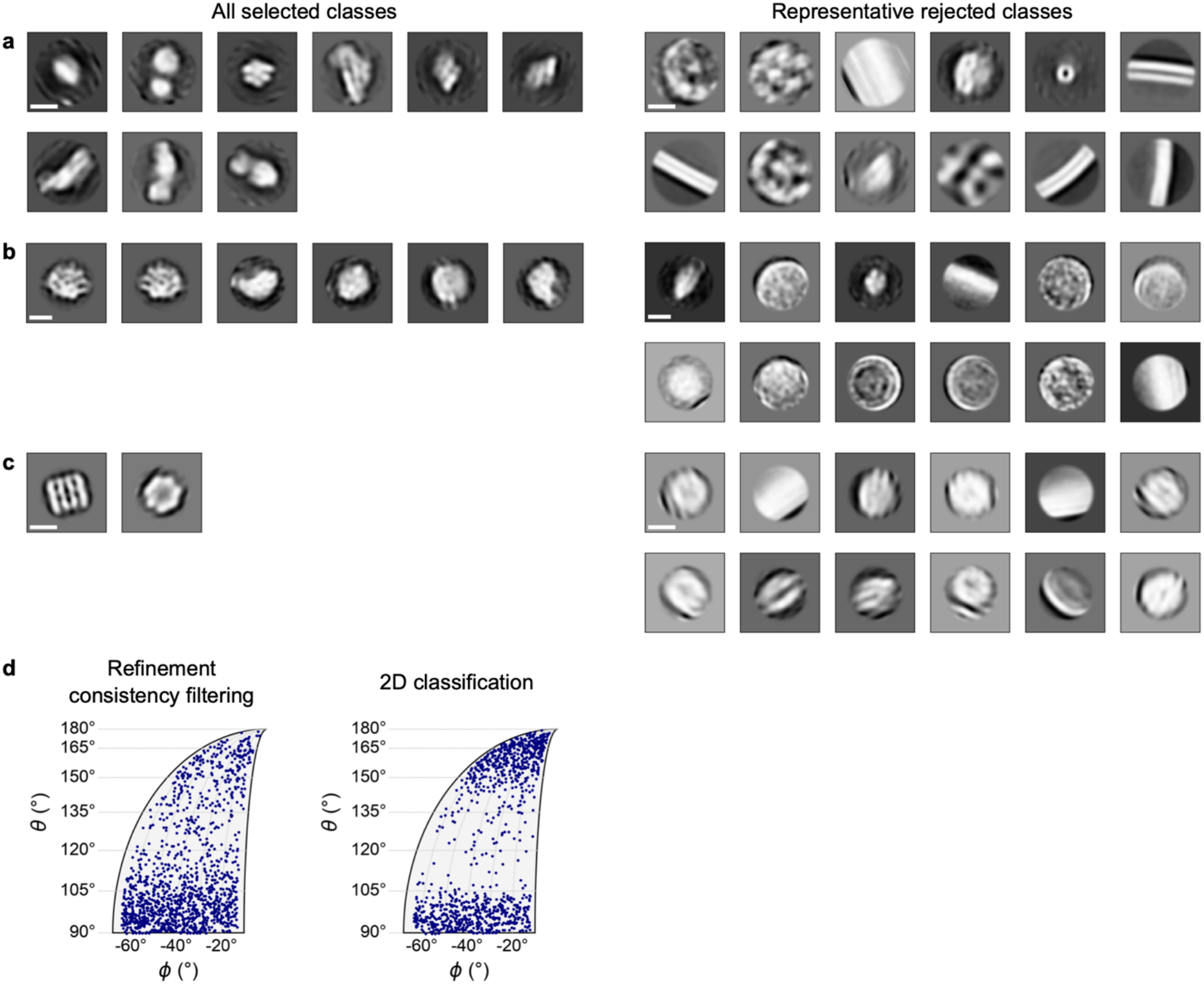
Curation by 2D classification of per-particle projections generated from tomogram picks. All selected class averages (left) and representative rejected class averages (right) are shown for **a**. 30S, **b**. 50S, and **c**. GroEL. Scale bars indicate 100 Å. **d**. The refined pose distributions for particles curated by refinement consistency filtering (left) and 2D classification (right) are compared for GroEL. 2D classification resolves only the top- and side-views well, resulting in a higher concentration of poses near the equator and pole.

**Figure S6.**
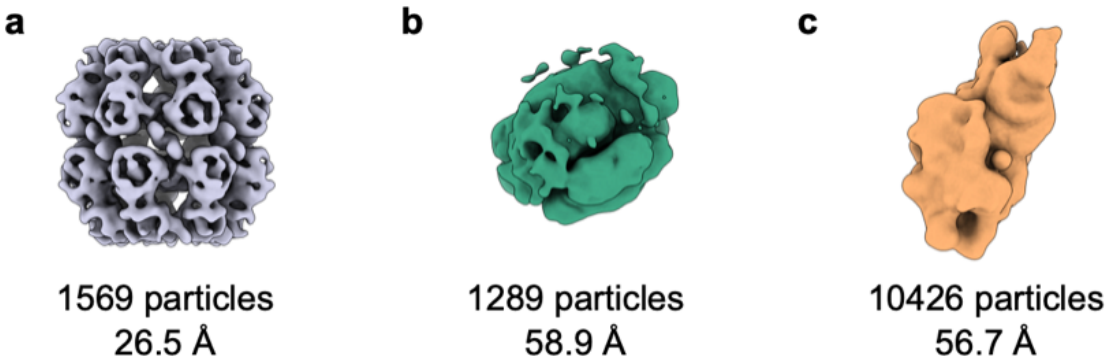
Curation by reference-free 3D classification. Template-matching picks were curated by reference-free 3D classification, with selection of the best class(es) based on visual inspection. The final refined maps are shown for **a**. GroEL, **b**. 50S, and **c**. 30S, with the particle counts and resolution listed below each map. FSC crossings above 100 Å were ignored because these spatial frequency shells have too few datapoints to be statistically reliable.

**Figure S7.**
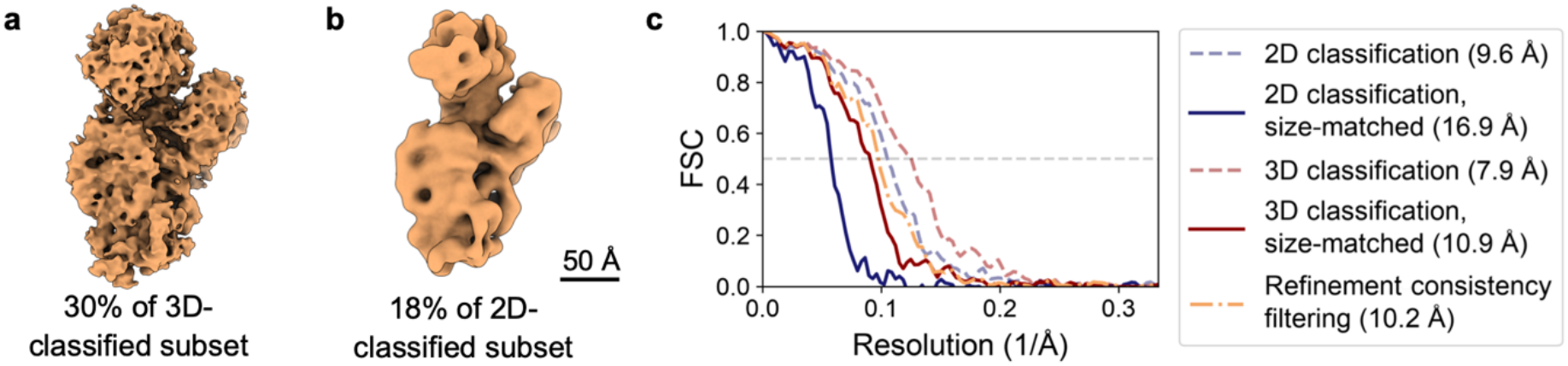
Comparison of refinement consistency filtering and size-matched classification controls for 30S curation. 3D and 2D classification respectively retained 3.3 and 5.6x more particles compared to refinement consistency filtering. To assess whether this gap drove resolution differences among these approaches, 1652 particles were randomly selected from the 3D- or 2D-classified subsets to match the size of the high-consistency subset. The refined maps from the resulting **a**. 3D and **b**. 2D classification size-matched controls are shown. **c**. The FSC curves for the full sets of classification picks and their size-matched controls are shown in dashed and solid lines, respectively. The refinement consistency filtering curve is shown in orange for reference.

